# Bacterial phospholipase A_2_ regulates lipid homeostasis, nutrient acquisition, stress responses and outer-membrane vesicle biogenesis

**DOI:** 10.64898/2026.12.16.774711

**Authors:** Katelyn P. Hustus, Kurni Kurniyati, Wangbiao Guo, Alimohammad Hojjatian, Michael J. Lynch, Jeremy Allegood, Can E. Senkal, Martin K. Safo, Brian R. Crane, Jun Liu, Chunhao Li

## Abstract

Phospholipase A_2_ (PLA_2_) enzymes play important roles in inflammation-associated human diseases and serve as virulence determinants in several bacterial pathogens. However, their physiological functions in oral pathogens and potential contributions to periodontitis remain poorly understood. Here, we characterized PGN1806, a previously uncharacterized PLA_2_ from *Porphyromonas gingivalis*, a keystone pathogen associated with periodontitis. Sequence and structural analyses revealed that PGN1806 contains a conserved patatin-like PLA_2_ catalytic domain, and biochemical characterization demonstrated its calcium-dependent phospholipase hydrolysis activity. Genetic and functional analyses revealed that PGN1806 contributes to lipid homeostasis, nutrient acquisition, biofilm formation, stress adaptation, gingipain production, and outer membrane vesicle biogenesis. Further mechanistic investigations provided insights into how PGN1806-mediated phospholipid metabolism may influence these diverse physiological processes. Collectively, these findings establish PGN1806 as a functional PLA_2_ that links phospholipid metabolism to bacterial physiology and pathogenic potential. This study highlights a previously underappreciated role of bacterial phospholipases in coordinating lipid homeostasis with cellular functions associated with bacterial virulence.

**AUTHOR SUMMARY:** Bacteria must efficiently acquire nutrients and adapt to changing environmental conditions to survive and cause disease. Although lipid metabolism is central to these processes, its contribution to the physiology and pathogenicity of oral bacteria remains poorly understood. In this study, we identify PGN1806 as a phospholipase A_2_ (PLA_2_) in *Porphyromonas gingivalis*, a major oral pathogen associated with periodontitis. Our findings reveal an unexpected connection between bacterial phospholipid metabolism and diverse physiological processes, including nutrient acquisition, stress adaptation, biofilm formation, virulence factor production, and outer membrane vesicle biogenesis. These findings uncover a previously unrecognized role for bacterial PLA_2_ in coordinating lipid homeostasis, environmental adaptation, and virulence-associated functions. Our study provides new insights into the biology and pathogenic potential of *P. gingivalis* and establishes a foundation for investigating similar mechanisms in other oral pathogens.

## INTRODUCTION

Phospholipases (PLAs) are a class of enzymes that hydrolyze phospholipids into fatty acids and other lipophilic substances [1, 2]. PLAs are diverse and can be classified into four major groups (A-D) based on their activity and catalytic targets [1, 3, 4]. Among these four groups, phospholipase A_2_ (PLA_2_) represents a superfamily of enzymes that hydrolyze the *sn-2* ester bond in a variety of different phospholipids, which can be divided into four subtypes, including secreted sPLA_2_, cytosolic cPLA_2_, calcium-independent iPLA_2_, and platelet-activating factor acetyl hydrolase oxidized lipoprotein associated lpPLA_2_ [1, 3, 5]. Among these four types, sPLA_2_ and cPLA_2_ are calcium-dependent [1, 2]. sPLA_2_ has been isolated from bee and snake venoms, mammalian tissues (e.g., pancreas), and bacterial pathogens [3, 6].

Human cPLA_2_ cleaves phospholipids to produce lysophospholipids (LPLs) and fatty acids [7, 8]. LPLs, such as lysophosphatidic acid (LPA), bind to G protein-coupled receptors (GPCRs) on the surface of immune cells (e.g., T cells and macrophages), and induce cell proliferation, differentiation, chemotaxis, and production of cytokines (e.g., IL-6 and IL-8) [9, 10]. Fatty acids such as arachidonic acids are precursors for the synthesis of leukotrienes LTA_4_ and LTB_4_ and prostaglandins (e.g., PGD_2_ and PGE_2_), a group of potent inflammatory mediators that are implicated in various diseases, including inflammatory diseases, autoimmune diseases, atherosclerosis, Alzheimer’s disease, and cancer [11, 12].

PLA_2_ enzymes have been characterized in several bacterial pathogens [13–15]. ExoU, a secreted PLA_2_ of *Pseudomonas aeruginosa*, induces host cell lysis and apoptosis and promotes inflammation via activation of mitogen-activated protein kinase (MAPK) signaling cascade [14, 16]. SlaA, a PLA_2_ of Group A *Streptococcus*, is required for its colonization in the upper respiratory tract of mice [17]. *Yersinia enterocolitica* PLA_2_ contributes to its colonization in mice [18]. Pat1, a PLA_2_, renders *Rickettsia parkeri* immune evasion and promotes the infection [13, 19]. Despite their importance in other pathogens, PLA_2_ enzymes have not been investigated in oral pathogens.

Periodontitis is a prevalent chronic inflammatory disease affecting nearly half of the adult population worldwide [20]. It is characterized by progressive destruction of the gingival tissues, alveolar bone loss, and, in severe cases, tooth loss [21–23]. The disease is initiated by microbial dysbiosis and driven by an uncontrolled host inflammatory response [22, 24]. Interestingly, clinical studies have reported that PLA_2_ levels in gingival crevicular fluid (GCF) are significantly elevated in patients with periodontitis compared with healthy individuals and return to normal levels following periodontal treatment, suggesting a close association between PLA_2_ activity and periodontal inflammation [25–27]. Accordingly, PLA_2_ has been proposed as a potential biomarker for assessing periodontal disease activity and severity [27, 28]. Despite these observations, the molecular sources of elevated PLA_2_ activity in periodontal tissues and the potential contribution of bacterial factors to this activity remain poorly understood.

*Porphyromonas gingivalis*, a keystone pathogen of periodontitis, contributes to periodontal dysbiosis and disease progression through the production of numerous virulence factors [29–32]. These include lipopolysaccharide (LPS) [33, 34], capsule [35–37], gingipains [38, 39], fimbriae [35, 40], the type IX secretion system (T9SS)[41–43], and outer membrane vesicles (OMVs) [44, 45], which collectively facilitate nutrient acquisition, host tissue damage, immune dysregulation, and bacterial virulence [35, 46–49]. Interestingly, *in vitro* studies have shown that *P. gingivalis* infection stimulates the production of host-derived PLA_2_ [50], raising an intriguing question whether *P. gingivalis* itself produces PLA_2_ enzymes that contribute to the overall PLA_2_ activity associated with periodontal disease.

The genomes of *P. gingivalis* encode two putative phospholipases, such as PGN1043 and PGN1806 in the ATCC 33277 strain [51–53]. In this study, we biochemically and functionally characterized PGN1806, establishing its function as a PLA_2_. Deletion of *pgn1806* resulted in several unexpected phenotypes associated with bacterial virulence, including altered biofilm formation, reduced gingipain production, impaired hemoglobin processing, and inhibition of OMV production. This work provides new insights into bacterial PLA_2_ biology and establishes a foundation for investigating its contribution to periodontal pathogenesis.

## RESULTS

### PGN1806 has phospholipase A_2_ (PLA_2_) activity

PGN1806 is a 339-amino-acid (aa) protein with a predicted molecular weight of 38.8 kDa. It is annotated as a patatin-like phospholipase domain (PNPLA)-containing protein in UniProt and as a conserved hypothetical protein with a Pat_ExoU_VipD-like domain in GenBank. To investigate its potential function, we performed sequence alignment of PGN1806 with Pat1, ExoU, and VipD, three well-characterized bacterial PLA_2_ enzymes [19, 54, 55]. The analysis revealed that PGN1806 contains a conserved PLA_2_ catalytic domain with three characteristic motifs: ^12^GxGxxG^17^, ^41^GxSxG^45^, and ^185^DGG^187^ (**Fig. 1A** and **Fig. S1**). We also compared the AlphaFold structure of PGN1806 to that of VipD (PBD: 4KYI), a PLA_2_ of *Legionella pneumophila* [55] and found that they contain a conserved PLA_2_ catalytic domain (**Fig. S2A**). Interestingly, PGN1806 has an extra helix (Helix A) near the catalytic site, which is absent in VipD (**Fig. S2B**). We next used AlphaFold 3 to generate a structural model of the PGN1806 dimer in the presence of Ca^2+^ ions and the potential substrate phosphatidylcholine (PC, 16:0-18:1)(**Fig. 1B**). Structural modeling predicted a potential Ca^2+^-binding site (pTM/iPTM = 0.82/0.76) (**Fig. 1C**). A recent cryo-EM structure of CapV, a PLA_2_ from *Acinetobacter baumannii* (PDB: 9WN0), revealed its interaction with phosphatidylethanolamine (PE) [56]. Structural comparison identified conservation of the catalytically important Ser43 and Asp185 residues in PGN1806 and CapV. The predicted substrate-binding configuration places the fatty-acid ester bond in close proximity to these two residues (**Fig. 1D**). Collectively, these sequence and structural analyses support the hypothesis that PGN1806 is a putative PLA2 with a potential PC-binding site and suggest that Ca²⁺ may contribute to its enzymatic activity.

**Figure 1.**
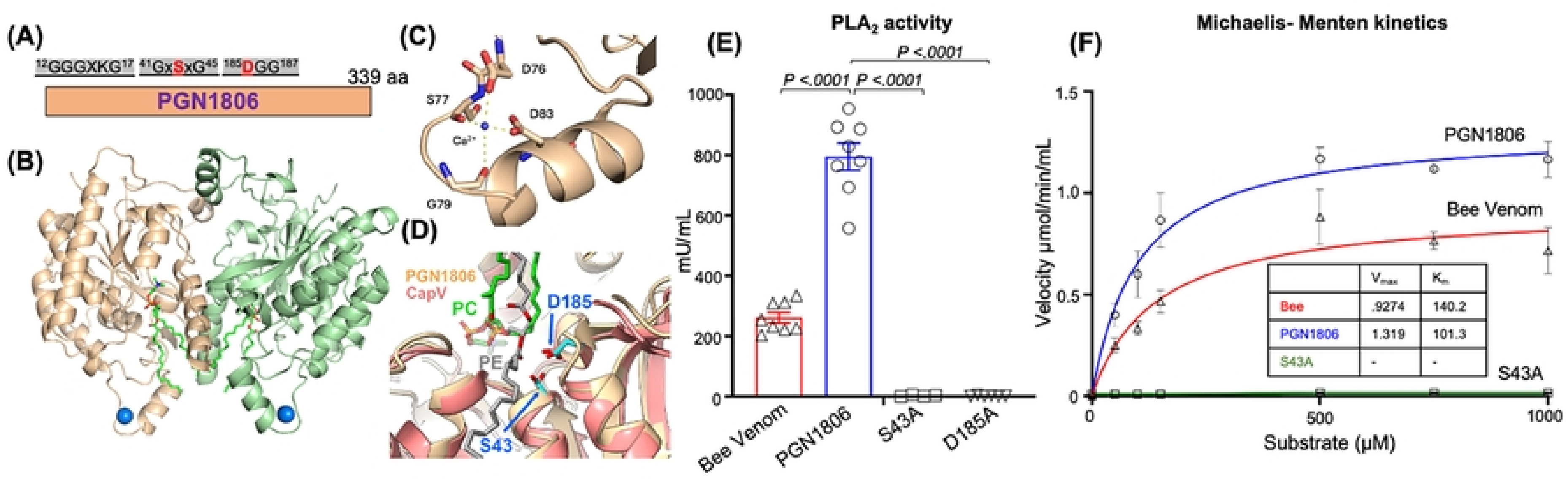
PGN1806 is a phospholipase A_2_ (PLA_2_) that hydrolyzes phosphatidylcholine (PC). **(A)** Diagram showing PGN1806 contains three conserved motifs identified the family of PLA_2_ enzymes. These motifs were identified through multiple sequence alignment. Numbers represent amino acid positions in the protein. Residues in red were mutated via site-directed mutagenesis. (**B)** Predicted dimeric structure of PGN1806 in complex with Ca^2+^ ions and the potential substrate phosphatidylcholine (PC), generated using AlphaFold 3. **(C)** Predicted Ca^2+^-binding site in PGN1806. **(D)** Superposition of the AlphaFold3 model of dimeric PGN1806 bound to PC and the cryo-EM structure of *Acinetobacter baumannii* anti-phage PLA_2_ (PDB: 9WN0) bound to phosphatidylethanolamine (PE). **(E)** Measurement of PGN1806 activity using a fluorometric PLA_2_ assay kit (Abcam, ab273278). Fluorescence was measured at excitation/emission wavelengths of 388/513 nm, and enzyme activity (mU/mL) was calculated using a standard curve, as described in the manufacturer’s protocol. Bee venom PLA_2_ (4 μM) was used as a positive control. S43A and D185A represent two site-directed PGN1806 mutants. Data from two independent experiments, with eight replicates (n = 8), are presented as means ± standard errors of the mean (SEM). Statistical significance was determined by one-way ANOVA followed by Tukey’s multiple comparisons test. **(F)** Enzyme kinetic analysis of PGN1806. Initial reaction velocities were measured at varying PC substrate concentrations and plotted against substrate concentrations to generate a Michaelis-Menten curve by nonlinear regression. *K_m_* and *V_max_* values were determined using GraphPad Prism (version 11.1.0).

To experimentally characterize its enzymatic activity, we expressed and purified full-length N-terminal His-tagged PGN1806 protein (rPGN1806) and two variants (S43A and D185A) in which the conserved residues Ser43 and Asp185 at the catalytic site of PLA_2_ were substituted with alanine. The recombinant proteins were purified to homogeneity manually or using fast protein liquid chromatography (FPLC) and size-exclusion chromatography (SEC) (**Fig. S3**). The enzymatic activity of recombinant proteins was then measured using a commercial PLA_2_ assay kit, with bee venom PLA_2_ serving as a positive control. Wild-type rPGN1806 exhibited readily detectable PLA_2_ activity in presence of calcium, whereas neither the S43A nor D185A variant showed detectable activity (**Fig. 1E**), indicating that both conserved residues are essential for PGN1806 catalytic activity. We next determined the enzyme kinetics (**Fig. 1F**). Bee venom PLA_2_ exhibited a *V_max_* of 0.9274 ± 0.1678 µmol/ min/mL and a *K_m_* of 140.2 ± 91.2 µM, whereas PGN1806 exhibited a *V_max_* of 1.319 ± 0.149 µmol/ min/mL and a *K_m_* of 101.3 ± 43.9 µM. As expected, S43A showed no detectable enzymatic activity. These results provide the first biochemical characterization of PGN1806, demonstrate its PLA_2_ activity, and identify Ser43 and Asp185 as essential residues for its catalytic activity.

### PGN1806 exhibits optimal PLA₂ activity under physiological conditions

Environmental conditions in the oral cavity, including pH, temperature, and calcium availability, fluctuate considerably and can potentially influence the enzymatic activity of PGN1806. To investigate the effects of these factors, we measured PLA₂ activity across a broad range of calcium concentrations (0 -20 mM) and pH values (pH 2.0-12.0), as well as at two different temperatures (room temperature vs 37°C). Our results demonstrated that calcium is required for the activity of PGN1806, with 2.0 mM Ca^2+^ supporting its optimal hydrolysis (**Fig. S4B**), which is consistent with the physiological concentration of Ca^2+^ in the human GCF [57]. The enzyme also exhibited optimal activity at pH 7.0 and 37°C (**Fig. S4C, D**), consistent with physiological conditions in the oral cavity. Notably, PGN1806 retained detectable enzymatic activity under extreme conditions (**Fig. S4B, C**), including high concentrations of Ca^2+^ (i.e., 14 mM) and high alkaline pH (i.e., pH 12.0), suggesting its tolerance to environmental variations. Collectively, these findings demonstrate that PGN1806 is optimally active under physiological conditions while retaining catalytic activity across a remarkably broad range of environmental conditions.

### Construction of a PGN1806 deletion mutant and its isogenic complemented strain

The *pgn1806* gene is located within a four-gene cluster comprising *pgn1805*, *pgn1806*, *pgn1807*, and *pgn1808* (**Fig. 2A**). To determine whether these genes are co-transcribed, we performed RT-PCR using three pairs of primers spanning adjacent genes. Amplification across all three intergenic regions indicated that the four genes are co-transcribed as a polycistronic operon (**Fig. 2B**). Furthermore, 5′-RACE identified a transcriptional start site (TSS) located 32 nucleotides upstream of the *pgn1805* start codon (**Fig. 2C**), indicating that *pgn1805* is the first gene in this operon. Sequence analysis of the upstream region of TSS did not reveal recognizable canonical −10 or −35 promoter elements (**Fig. 2D**) and other transcriptional regulators-binding sites, such as extracytoplasmic sigma factors, identified in *P. gingivalis* [58–60], suggesting that transcription of this operon may be driven by a previously unidentified promoter.

**Figure 2.**
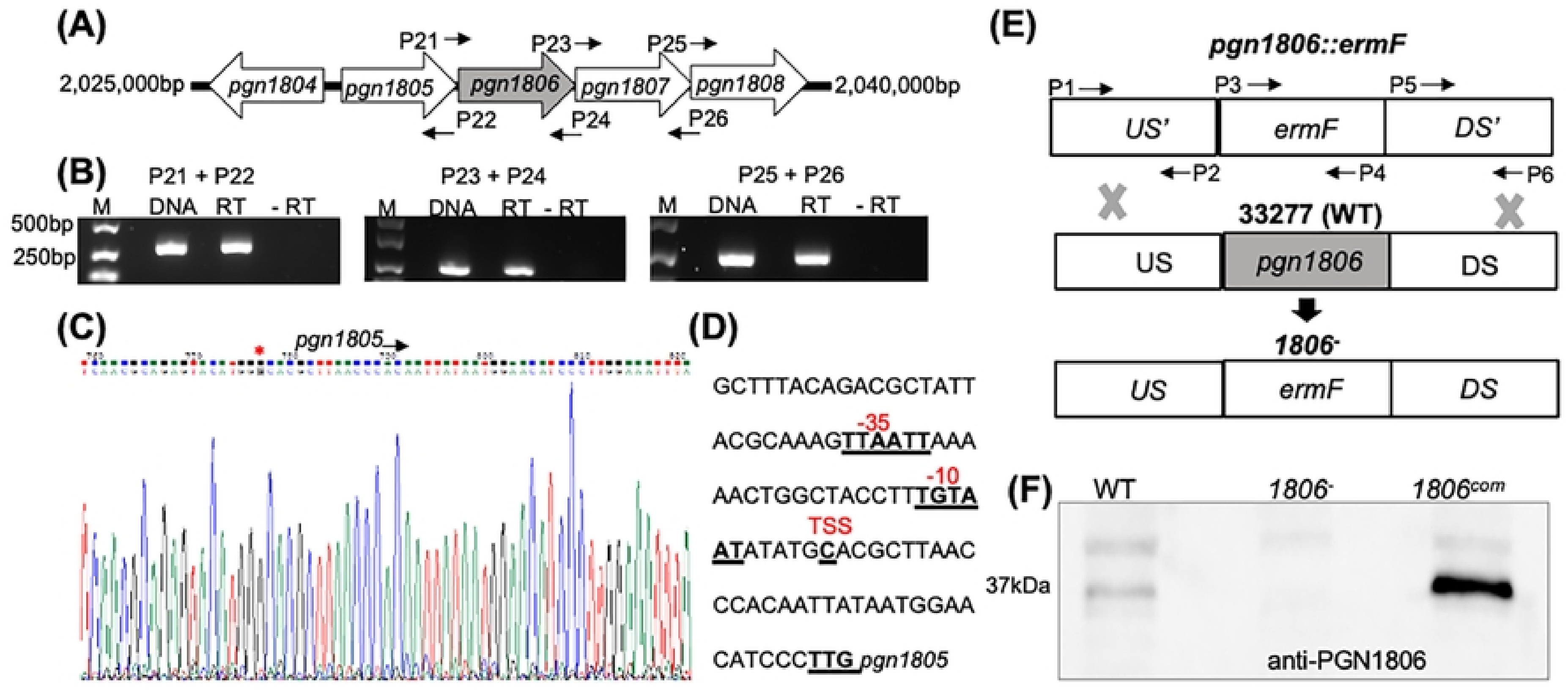
Transcriptional organization and mutagenesis of the *pgn1806* gene. **(A)** Schematic representation of the multigene operon containing *pgn1806*. Numbers indicate nucleotide positions on the chromosome of *P. gingivalis* ATCC 33277. Letters and arrows indicate the positions and orientations of PCR primers. **(B)** Co-transcriptional analysis of genes within the operon by RT-PCR. Primer pairs spanning adjacent genes were used to amplify the corresponding intergenic regions from cDNA. The positions and orientations of the primers are indicated in (A), and primer sequences are provided in Table S1. Reactions performed without reverse transcriptase (-RT) served as negative controls, while genomic DNA was used as a positive control. RT-PCR products were separated by electrophoresis on 2% agarose gels. M, DNA marker. **(C)** Identification of the transcriptional start site (TSS) upstream of *pgn1805* by 5′RACE. A representative sequencing chromatogram shows the identified TSS (asterisk) upstream of *pgn1805*. The arrow indicates the direction of transcription. **(D)** DNA sequences upstream of the identified TSS. The predicted −10 and −35 promoter regions and the TSS are highlighted in red. TTG indicates the start codon of *pgn1805*. **(E)** Schematic illustration of the strategy used to generate an in-frame deletion mutant by replacing *pgn1806* with an *ermF* resistance cassette. The knockout construct (*pgn1806::ermF*) was generated by two-step PCR using the primers indicated. The resulting construct was introduced into ATCC 33277 (WT) by electroporation. A representative mutant clone (*1806⁻*) was selected for subsequent phenotypic characterization. **(F)** Immunoblot analysis of PGN1806 expression in *P. gingivalis* WT, the *1806⁻* mutant, and its isogenic complemented strain (*1806^com^*) using a rat-derived polyclonal anti-PGN1806 antibody.

To investigate the biological function of PGN1806, we constructed an *in-frame* deletion mutant in *P. gingivalis* ATCC 33277 strain (WT) by replacing the entire *pgn1806* gene with an erythromycin resistance cassette (*ermF*) using a two-step PCR-based allelic exchange strategy (**Fig. 2E**). The resulting mutant (*1806^−^*) was subsequently complemented *in trans* using the *P. gingivalis* shuttle vector pG108K [61] (**Fig. S5**). To verify the deletion and complementation, we generated a PGN1806-specific antibody (αPGN1806) and then examined its expression by immunoblotting. As expected, PGN1806 expression was completely abolished in the *1806^−^* mutant and successfully restored in the complemented strain (*1806^com^*) (**Fig. 2F**). Notably, PGN1806 level in *1806^com^* was higher than that in the WT strain, likely due to the presence of multiple copies of the shuttle vector, resulting in increased gene copies and protein production.

### PGN1806 is essential for *P. gingivalis* growth in chemically defined medium (CDM)

To determine whether PGN1806 is required for bacterial growth, we compared the growth of the WT, *1806^−^*, and *1806^com^* strains in TSB [62], 50% heat-inactivated rabbit serum (HI-RS) [63], and CDM [64]. All three strains exhibited comparable growth in TSB and HI-RS (**Fig. 3A, B**). In contrast, the *1806^−^* mutant was unable to grow in CDM, whereas both the WT and complemented strains grew normally (**Fig. 3C**), indicating that PGN1806 is essential for *P. gingivalis* growth under chemically defined conditions. As an asaccharolytic bacterium, *P. gingivalis* relies primarily on proteins, peptides, and amino acids as sources of carbon, nitrogen, and energy [52]. Accordingly, bovine serum albumin (BSA) is included in CDM as the primary protein source [64]. To investigate the basis of the growth defect, we first supplemented CDM with various phospholipids and fatty acids; however, none of these supplements restored growth of the *1806^−^* mutant. Interestingly, replacing raw BSA with fatty acid-free crystalline BSA restored mutant growth in CDM (**Fig. 3D**). Supplementation with hydrolyzed casein also rescued the mutant growth (**Fig. 3E**). These findings indicate that the growth defect of*1806^−^* in CDM is unlikely to result from limited lipid availability but is instead associated with the form and/or processing of protein-derived nutrients. Collectively, these results implicate PGN1806 in the processing and/or utilizing proteinaceous nutrients, a function that is critical for *P. gingivalis* growth.

**Figure 3.**
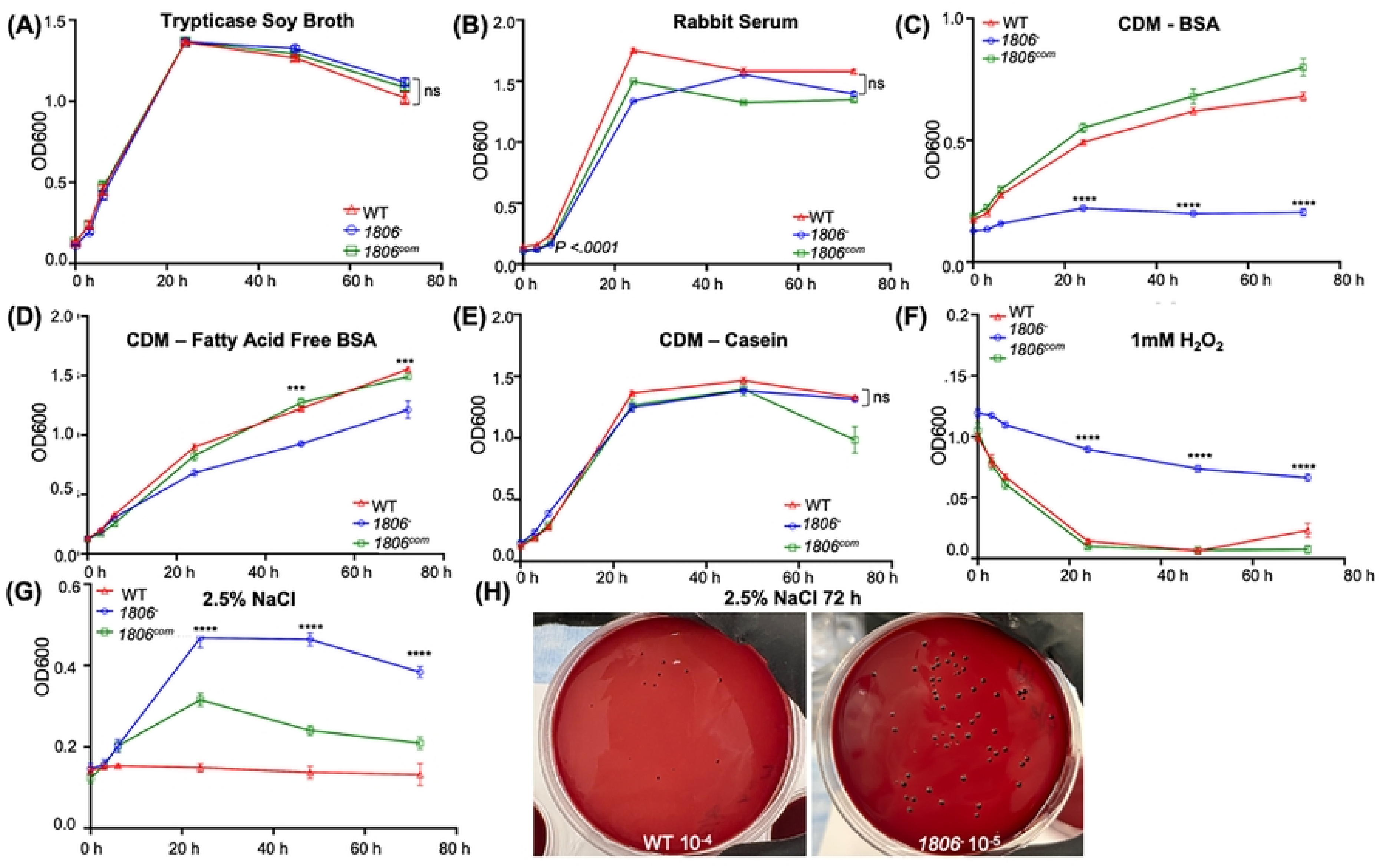
Effects of PGN1806 on *P. gingivalis* growth under different culture conditions and stress exposures. Growth curves of *P. gingivalis* WT, *1806⁻*, and *1806^com^* strains in **(A)** TSB medium, **(B)** 50% heat-inactivated rabbit serum (HI-RS), and **(C)** chemically defined medium (CDM). Bacterial growth was monitored by measuring optical density at 600 nm (OD₆₀₀) at 0, 3, 6, 24, 48, and 72 h. **(D)** Growth of the three strains in CDM supplemented with fatty acid-free bovine serum albumin (BSA) as the nutrient source. **(E)** Growth of the three strains in CDM supplemented with hydrolyzed casein. **(F, G)** Growth of the three strains in TSB supplemented with 1 mM H₂O₂ or 2.5% NaCl to assess oxidative and osmotic stress tolerance, respectively. **(H)** Survival of *P. gingivalis* WT and *1806⁻* strains following 72 h exposure to 2.5% NaCl, as determined by serial dilution and plating on blood agar. Images shown here are colonies recovered from the WT (10^4^-fold dilution) and *1806⁻* mutant (10^5^-fold dilution). For bacterial growth curves, data are presented as means ± SEM from five technical replicates (n = 5). Statistical significance was determined using two-way ANOVA followed by the appropriate multiple comparison test for each dataset. *** *P* < 0.001, **** *P* < 0.0001.

### Loss of PGN1806 increases *P. gingivalis* stress resistance and biofilm formation

To investigate whether PGN1806 contributes to bacterial stress responses, we compared the growth of the WT, *1806^−^*, and *1806^com^* strains in TSB supplemented with 1 mM H₂O₂ or 2.5% NaCl to assess resistance to oxidative and osmotic stress, respectively. Surprisingly, the *1806^−^* mutant was found to be more resistant to both oxidative and high-osmolarity stress compared with the WT and complemented strains (**Fig. 3F, G**). To validate this observation, *P. gingivalis* WT and the mutant cultures grown in TSB containing 2.5% NaCl were recovered at 72 h, serially diluted, and then plated onto TSB blood agar. Consistent with the growth patterns observed in liquid cultures, the *1806^−^* mutant produced significantly more colonies than the WT strain (**Fig. 3H**). These findings demonstrate that deletion of *pgn1806* enhances bacterial survival under oxidative and osmotic stress conditions, suggesting that PGN1806 may negatively regulate bacterial stress resistance.

Bacterial adaptation to environmental stress is frequently accompanied by a shift toward sessile growth and enhanced biofilm formation [65, 66]. Given the increased stress resistance of the *1806^−^* mutant, we hypothesized that PGN1806 might also regulate biofilm development. To test this hypothesis, we first assessed *P. gingivalis* biofilm formation using a standard microtiter plate assay in 96-well flat-bottom plates [62, 67]. The *1806^−^* mutant exhibited significantly (*p*< 0.001) greater biofilm formation than both the WT and complemented strains (**Fig. 4A, B**). To validate these findings, we examined biofilms formed on glass coverslips in static 12-well plates by microscopy [63]. Consistent with the microtiter plate assay, the *1806^−^* mutant formed substantially more robust biofilms than the WT and *1806^com^* strains, as demonstrated by representative top-down and *x-z* cross-sectional images (**Fig. 4C, D**). Collectively, these results establish PGN1806 as a negative regulator of biofilm formation and suggest that PGN1806 deficiency promotes an adaptive phenotype characterized by enhanced stress tolerance and increased biofilm development.

**Figure 4.**
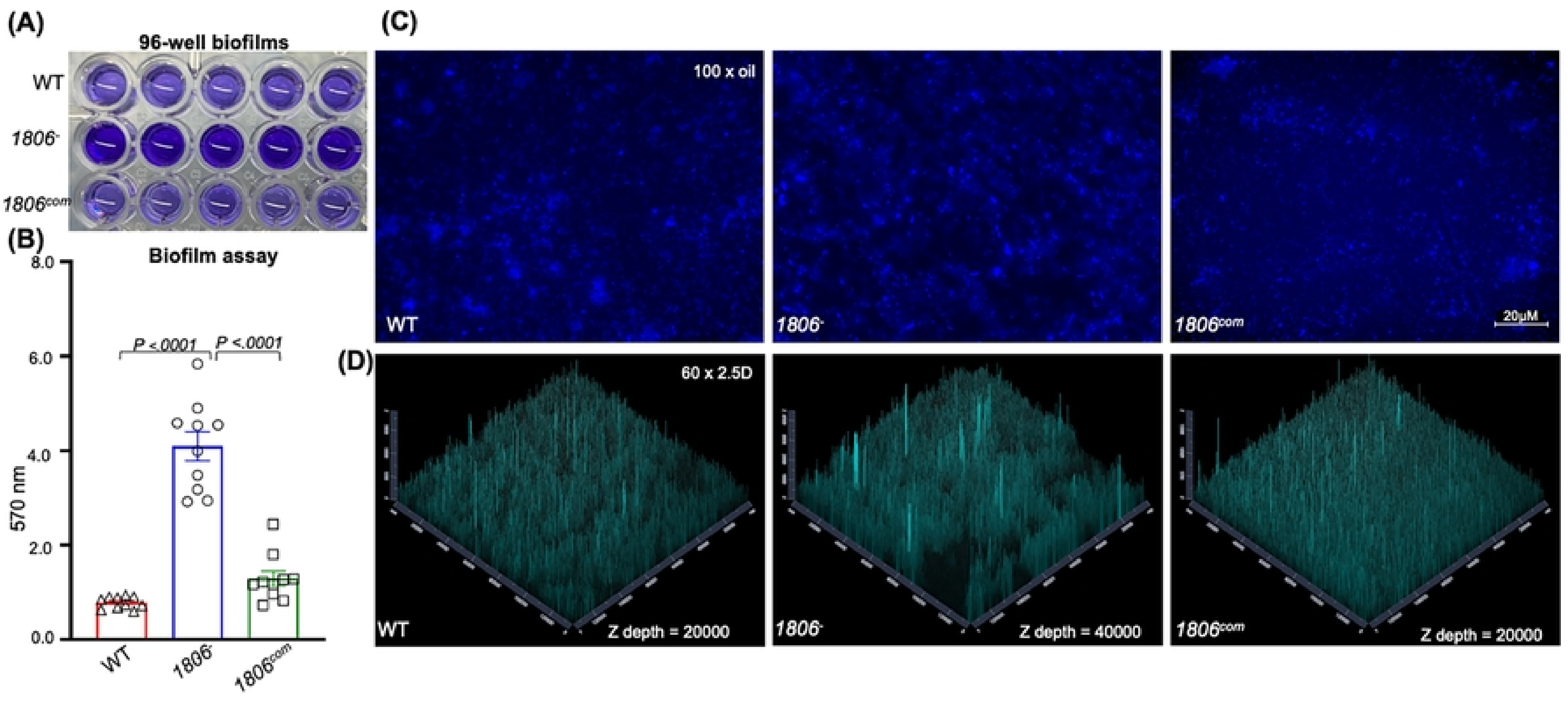
Effects of PGN1806 on *P. gingivalis* biofilm formation. **(A)** Representative image of *P. gingivalis* biofilms formed in static 96-well microtiter plates, as described in Materials and Methods. **(B)** Quantification of biofilm formation by the WT, *1806⁻*, and *1806^com^* strains, determined by measuring absorbance at 570 nm (OD_570_). Nine replicates (n = 9) from three independent experiments were included. Statistical significance was assessed by one-way ANOVA followed by Tukey’s multiple-comparison tests (*P* < 0.05). **(C, D)** Microscopic analysis of biofilms formed by the WT, *1806⁻*, and *1806^com^* strains. Biofilms were grown on sterile glass coverslips in 12-well plates for 5 days at 37°C under anaerobic conditions, washed with PBS, fixed with 4% paraformaldehyde, and stained with DAPI. Upper panels show representative fluorescence images acquired using a KEYENCE BZ-X Series All-in-One fluorescence microscope. Lower panels show confocal laser scanning microscopy images acquired using a Zeiss LSM 880 microscope (Carl Zeiss, Germany) equipped with a 100× objective to assess biofilm thickness and three-dimensional architecture. Fluorescence intensity data were analyzed using Zeiss software to generate two-dimensional representations of biofilm structure (2.5D reconstructions).

### Loss of PGN1806 impairs RgpB maturation and OMV association

Gingipains, including RgpA, RgpB, and Kgp, are major cysteine proteases of *P. gingivalis* that contribute to multiple aspects of its pathophysiology, including nutrient acquisition, stress adaptation, biofilm formation, invasion, and immune evasion [68–70]. Gingipains are synthesized as inactive proenzymes, secreted through T9SS, and subsequently undergo proteolytic processing to remove inhibitory pro-domains and generate mature, enzymatically active proteases [42, 43, 71, 72]. Following maturation and secretion, gingipains can be released into the extracellular milieu, retained on the bacterial cell surface, or associated with OMVs [73–75]. Interestingly, previous studies have implicated RgpA and RgpB in negatively influencing stress resistance and biofilm formation [48, 76], phenotypes that closely resemble those observed following PGN1806 deletion. We therefore hypothesized that PGN1806 may influence bacterial stress adaptation and biofilm formation, at least in part, by modulating gingipain production and/or maturation.

To investigate this possibility, we examined RgpB production and distribution in whole-cell lysates, culture supernatants, and purified OMVs from the WT, *1806^−^*, *1806^com^*, and *ΔporT* strains, with the latter serving as a T9SS-deficient control [77]. Immunoblotting with an anti-RgpB antibody revealed a marked reduction in mature RgpB (∼45 kDa)[71, 78], accompanied by increased accumulation of the unprocessed pro-RgpB (∼75 kDa) in whole-cell lysates of the *1806^−^* mutant compared with the WT and complemented strains (**Fig. 5A**). Notably, deletion of *pgn1806* did not produce an evident change in the amount of RgpB detected in culture supernatants (**Fig. 5B**); however, RgpB was undetectable in OMVs isolated from the mutant (**Fig. 5C**). These findings suggest that PGN1806 deficiency primarily affects RgpB processing and its association with OMVs rather than causing a general defect in RgpB secretion.

**Figure 5.**
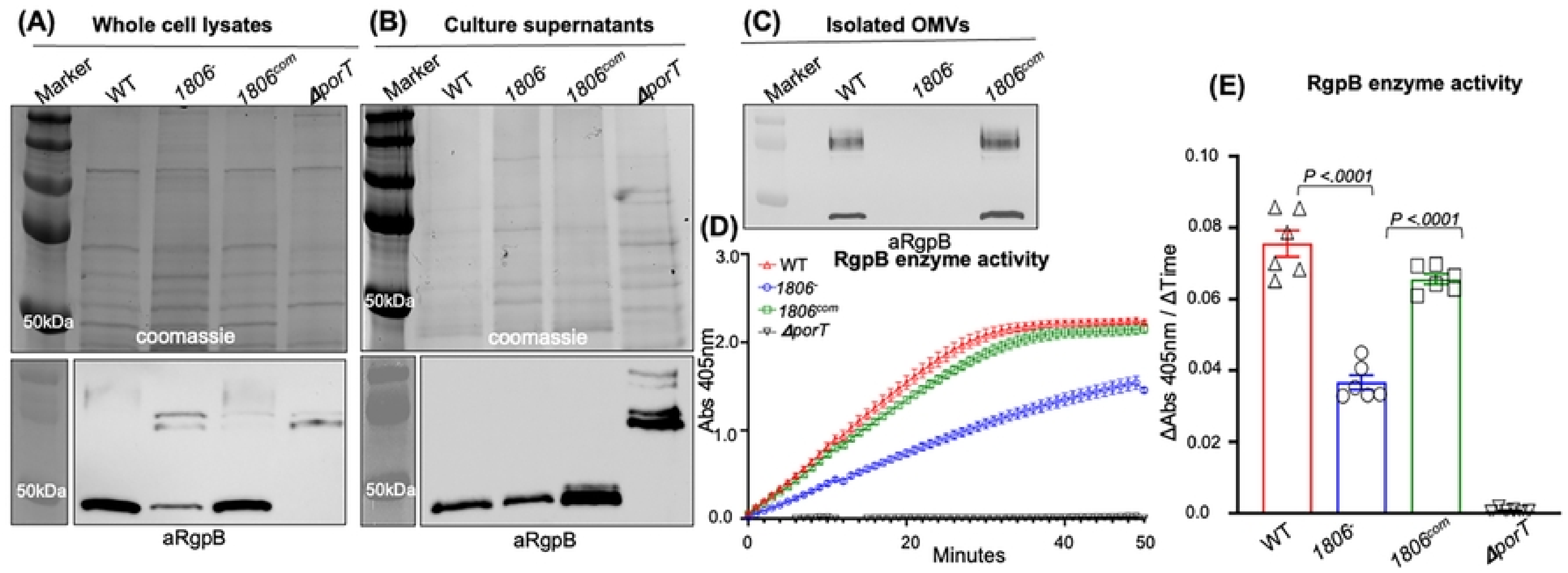
Effects of PGN1806 on RgpB production and arginine protease activity. (A-C) Detection of RgpB in *P. gingivalis* whole-cell lysates (A), culture supernatants (B), and OMVs (C) by immunoblotting with an anti-RgpB antibody. Comparable amounts of samples from the WT, *1806⁻*, *1806^com^*, and *ΔporT* (T9SS-deficient) strains were separated by SDS-PAGE and analyzed by immunoblotting. Culture supernatants and OMVs were prepared as described in Materials and Methods. **(D-E)** Measurement of arginine protease activity using Nα-benzoyl-DL-arginine 4-nitroanilide hydrochloride (BAPNA) as the substrate. Overnight *P. gingivalis* cultures were harvested, washed, and resuspended in 1× PBS. Reactions were performed in 96-well plates in a final volume of 200 µL and initiated by adding 5.0 × 10^6^ bacterial cells suspended in PBS. The release of p-nitroaniline was monitored by measuring absorbance at 405 nm using a Varioskan LUX multimode microplate reader at 37°C for 50 min. (D) Representative kinetic profiles of the BAPNA assay, showing the change in absorbance at 405 nm over time. (E) Arginine protease activity was calculated as the rate of change in absorbance (ΔA405/min), using the maximum linear slope of each reaction. Data in (E) are presented as means ± SEM (n = 6). Statistical significance was determined by one-way ANOVA followed by Tukey’s multiple comparisons test.

To further determine whether these alterations affect RgpB enzymatic function, we measured its arginine-specific protease activity using Nα-benzoyl-DL-arginine *p*-nitroanilide hydrochloride (BAPNA) as a chromogenic substrate, as previously described [79]. Consistent with the immunoblotting results, the *1806^−^* mutant exhibited substantially (*p*<0.001) reduced arginine-specific protease activity compared with the WT and complemented strains, although residual activity remained detectable (**Fig. 5D, E**). In contrast, the *ΔporT* mutant exhibited nearly abolished activity, consistent with its established T9SS-deficient phenotype [77]. Collectively, these results demonstrate that PGN1806 is required for optimal RgpB maturation, its association with OMVs, and arginine-specific protease activity. The impaired RgpB function may contribute to the altered nutrient utilization, stress resistance, and biofilm formation observed in the *1806^−^* mutant.

### Deletion of *pgn1806* impairs OMV biogenesis in *P. gingivalis*

*P. gingivalis* produces abundant OMVs that package a diverse array of T9SS-secreted virulence factors, including RgpB and other gingipains [45, 74, 75]. Given the absence of RgpB in OMVs isolated from the *1806^−^* mutant, we reasoned that PGN1806 might play a broader role in OMV biogenesis. To investigate this possibility, we isolated OMVs from the WT, *1806^−^*, and *1806^com^* strains and then examined their ultrastructures by cryo-electron microscopy (cryo-EM). Both the WT and complemented strains produced abundant OMVs displaying considerable size heterogeneity (**Fig. 6A, C**). In contrast, substantially fewer OMVs were observed in preparations from the *1806^−^* mutant (**Fig. 6B**), suggesting a defect in OMV production. Interestingly, cryo-EM also revealed electron-dense materials associated with OMV surfaces (**Fig. 6A-C**), as well as lipid droplet-like structures in OMV preparations from all three strains (**Fig. 6A-C**). We speculate that these electron-dense materials may represent heme or heme-associated protein complexes. 2D classification of approximately 2,000 particles extracted from 124 micrographs revealed the membrane architecture and morphological diversity of WT OMVs (**Fig. 6D** and **Fig. S6**). The OMV membranes were resolved as two parallel curved density lines separated by approximately 3-4 nm, consistent with the two leaflets of a lipid bilayer. The vesicles exhibited substantial variations in membrane curvature, with diameters ranging from 25 to 280 nm. To independently validate and quantify the cryo-EM observations, we analyzed OMV abundance and size distribution by flow cytometry (**Fig. S7**). Consistent with the cryo-EM findings, the *1806⁻* mutant exhibited a pronounced reduction in both OMV abundance and size relative to the WT and complemented strains (**Fig. 6E, F**). Collectively, these findings identify PGN1806 as an important determinant of OMV biogenesis in *P. gingivalis*, influencing both OMV production and size,

**Figure 6.**
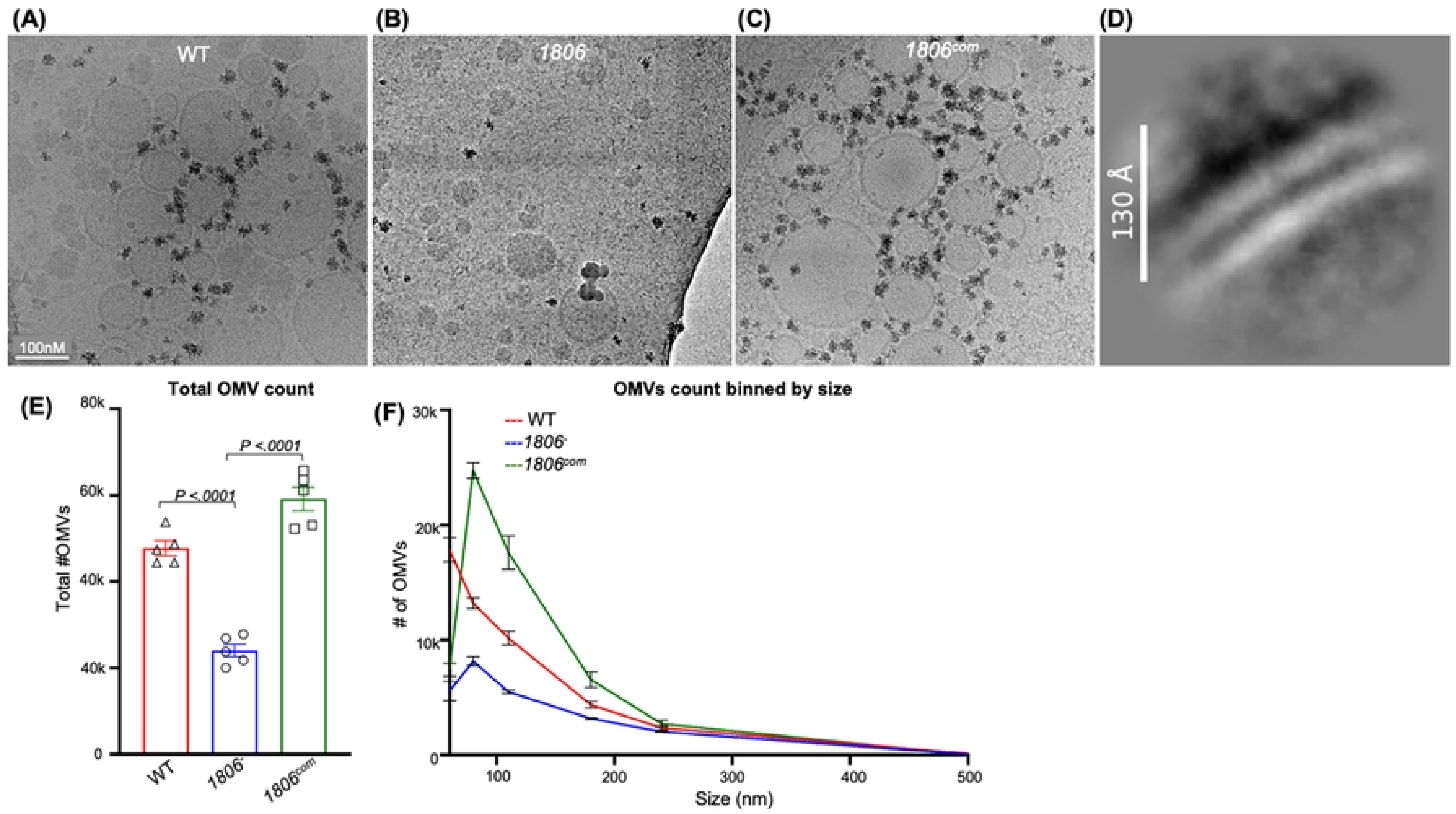
Characterization of OMVs produced by *P. gingivalis* WT, *1806⁻*, and *1806^com^* strains. (A-C) Representative cryo-EM images of OMVs isolated from *P. gingivalis* WT (A), *1806⁻* (B), and *1806^com^* (C) strains. OMVs were isolated by filtration followed by ultracentrifugation, as described in Materials and Methods. Cryo-EM images were acquired using a Glacios transmission electron microscope operated at 200 kV and equipped with a K3 direct electron detector. **(D)** Representative two-dimensional (2D) class averages of *P. gingivalis* OMVs. 2D class averages were generated from approximately 2,000 particles selected from 124 micrographs. Images were acquired using a Tundra cryo-transmission electron microscope operated at 100 kV and equipped with a Ceta-F CMOS camera. **(E)** Quantification of OMVs isolated from the three *P. gingivalis* strains using a Cytek Aurora flow cytometer equipped with an Extra Small Particle Detector. **(F)** Size distribution of OMVs from the three strains. OMVs were grouped into the indicated size categories (<80, 80, 120, 180, 240, and 500 nm) to compare their size distributions. Data in (E) are presented as means ± SEM (n = 5). Statistical significance was determined by one-way ANOVA followed by Tukey’s multiple comparisons test.

### PGN1806 plays an important role in heme and hemoglobin utilization

Heme acquisition from host hemoglobin is essential for the survival of *P. gingivalis*, which relies on hemagglutination, hemolysis, and proteolytic degradation of hemoglobin to acquire this essential nutrient [80–82]. Given the altered nutrient utilization phenotype of the *1806^−^* mutant, we investigated whether PGN1806 contributes to hemoglobin degradation and heme acquisition. We first performed hemagglutination assays and observed a slight reduction in hemagglutination by the *1806^−^* mutant compared with the WT and complemented strains (**Fig. S8**). We next evaluated the ability of the WT, *1806^−^*, and complemented strains to process hemoglobin and acquire heme using a sheep blood-based spectrophotometric assay. Culture samples were collected at 24, 48, and 72 h, and their absorbance spectra were recorded using a microplate reader. Absorbances at 414 nm, corresponding primarily to heme-associated signals, and 540 nm, reflecting intact hemoglobin, were monitored to assess the depletion of extracellular heme- and hemoglobin-containing components over time. Compared with the WT and complemented strains, the *1806^−^* mutant exhibited a reduced capacity to deplete these components from the extracellular medium, as evidenced by differences in the absorbance profiles at both wavelengths (**Fig. 7A-C**) and lower relative depletion percentages (**Fig. 7D, E**). Notably, at 24 h, relative heme depletion decreased from 41% in the WT to 13% in the *1806^−^* mutant, whereas relative hemoglobin depletion decreased from 20% in the WT to undetectable levels in the mutant. Collectively, these findings suggest that PGN1806 contributes to efficient hemoglobin processing and heme acquisition, potentially facilitating the utilization of heme and other hemoglobin-derived nutrients by *P. gingivalis*.

**Figure 7.**
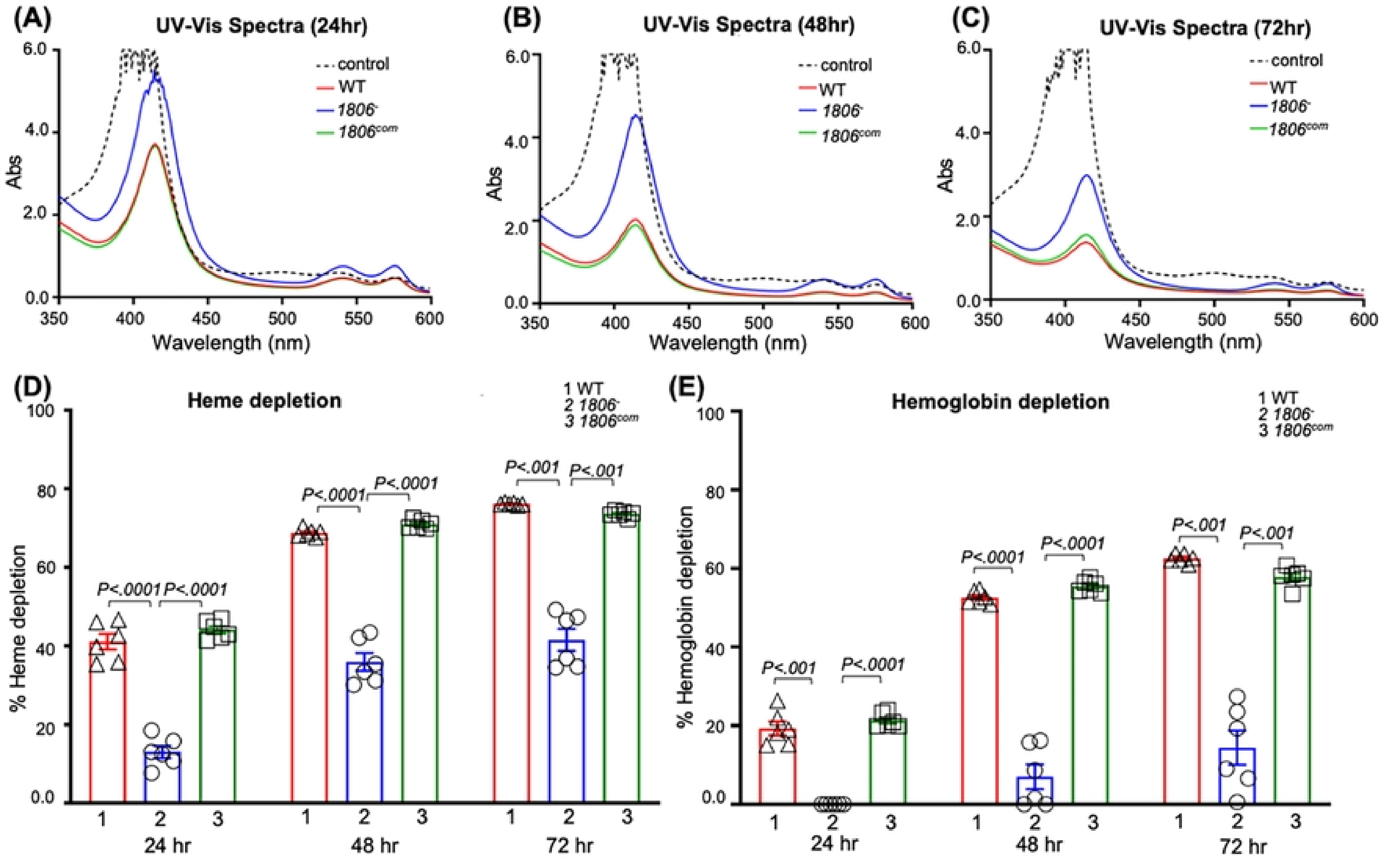
Assessment of heme and hemoglobin depletion by *P. gingivalis*. This assay was performed using sheep blood, as described in Materials and Methods. **(A-C)** Representative UV-Vis spectra of culture supernatants collected from the three *P. gingivalis* strains grown in PBS supplemented with 5% sheep blood for 24, 48, and 72 h, respectively. Control: PBS only with sheep red blood cells. (**D, E)** Relative heme (414 nm) and hemoglobin (540 nm) depletion by the three *P. gingivalis* strains. Samples containing 5% sheep blood were incubated with either PBS alone (control) or the indicated bacterial strains. Supernatants were collected at 24, 48, and 72 h, and absorbance was measured at 414 and 540 nm. Relative heme and hemoglobin depletion was calculated using the following equation: % heme/hemoglobin = 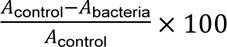, where *A*_control_ and *A*_bacteria_ represent the absorbance values of the corresponding bacteria-free controls and bacteria-containing samples, respectively. Data from two independent experiments, each performed with triplicate measurements, were pooled (n = 6) and are presented as means ± SEM. Statistical significance was determined by two-way ANOVA followed by Tukey’s multiple-comparisons test.

### PGN1806 contributes to phospholipid metabolism

Our biochemical study established PGN1806 as a PLA₂ capable of hydrolyzing phospholipids. Given this enzymatic activity, we hypothesized that deletion of *pgn1806* would disrupt phospholipid metabolism and thus alter the cellular lipid profile of *P. gingivalis*. To test this hypothesis, we performed targeted lipidomic analysis comparing the lipid profiles of the WT and *1806^−^* strains, particularly focusing on phosphatidylcholine (PC) and lysophosphatidyl-choline (LPC), which represent the substrate and product, respectively, of PLA₂-mediated PC hydrolysis. Targeted lipidomic analysis revealed that the *1806^−^* mutant exhibited significantly elevated levels of both total PC (*p* < 0.01) and LPC (*p <* 0.001) compared with the WT strain (**Fig. 8A**). Further analysis showed that this accumulation involved multiple PC (e.g., 16:0, 16:1, 18:0 and 18:1) and LPC (16:9, 18:1, 18:0 and 22:0) species rather than being restricted to individual lipid species (**Fig. 8B-F**). These findings demonstrate that loss of PGN1806 substantially remodels the phospholipid profile of *P. gingivalis*, leading to the accumulation of multiple PC and LPC species. Collectively, these results provide strong evidence that PGN1806 contributes to phospholipid metabolism and lipid homeostasis in *P. gingivalis*, consistent with its established PLA₂ activity.

**Figure 8.**
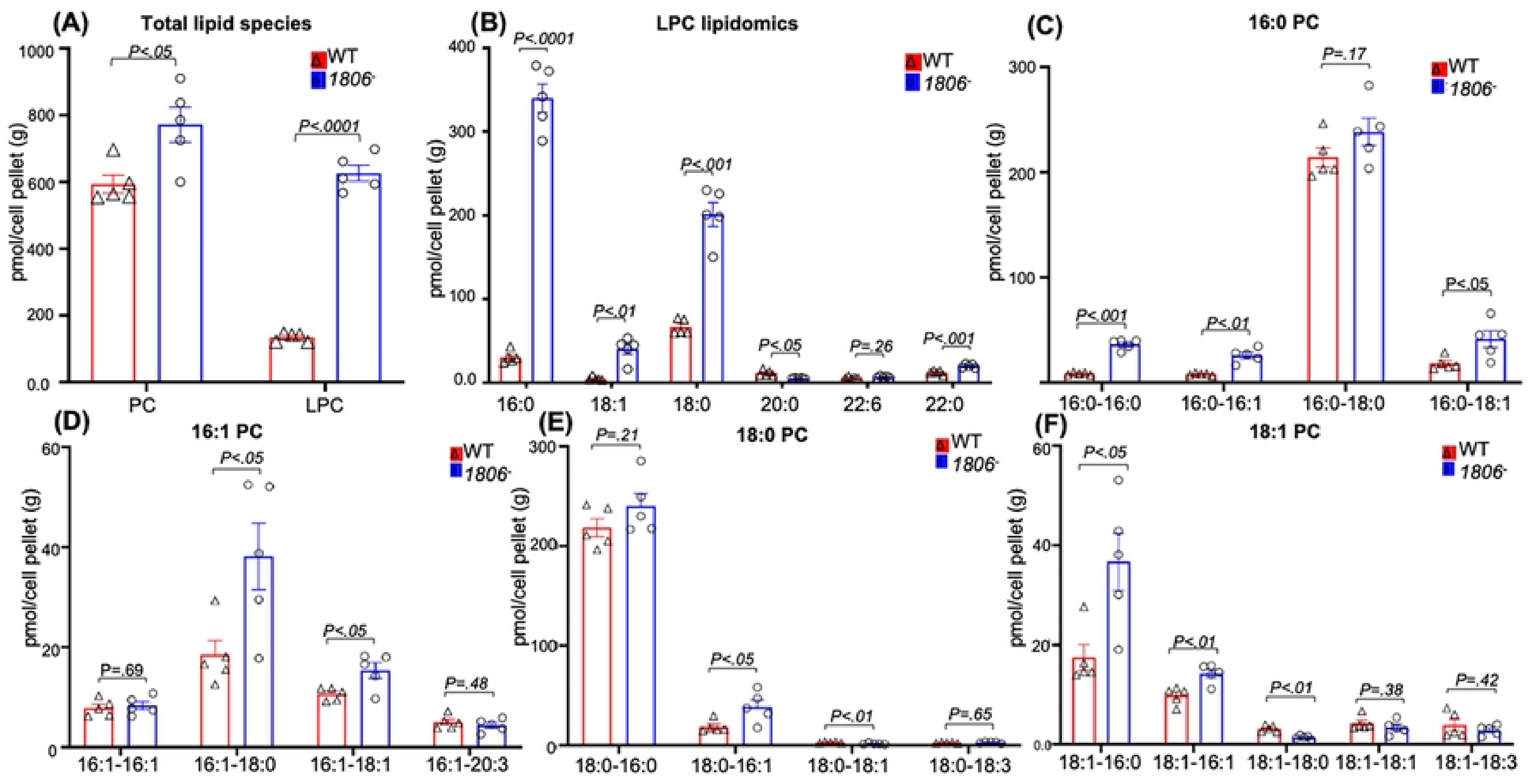
Targeted lipidomic analysis reveals accumulation of phosphatidylcholine (PC) and lysophosphatidylcholine (LPC) species following deletion of *pgn1806*. **(A)** Comparison of the total abundance of targeted PC and LPC species in *P. gingivalis* WT and *1806⁻* strains. **(B)** Relative abundance of individual LPC species, showing increased accumulation in the *1806⁻* mutant. **(C-F)** Relative abundance of PC species containing the indicated fatty acyl chains: 16:0 (C), 16:1 (D), 18:0 (E), and 18:1 (F), showing enrichment of these PC species in the *1806⁻* mutant compared with WT. Data are presented as means ± SEM (n = 5 replicates). Statistical significance was determined using two-way Anova followed by Tukey’s multiple comparison test (A-F).

## DISCUSSION

PLA₂ enzymes play important roles in membrane remodeling, lipid metabolism, and host-pathogen interactions [1, 3, 83]. Although bacterial PLA₂ enzymes have been characterized in several pathogens [19, 84, 85], their biological functions in oral bacteria remain poorly understood. In this study, we identified and functionally characterized PGN1806, a previously uncharacterized PLA₂ in *P. gingivalis*. Our biochemical analyses demonstrated that PGN1806 exhibits calcium-dependent phospholipase activity across a broad range of pH, with an optimal activity at 37°C (**Fig. 1** & **Fig. S3**). Sequence and structural modeling analyses identified conserved catalytic residues and a potential calcium-binding site, supporting its classification as a calcium-dependent PLA₂ (**Fig. 1**). Notably, PGN1806 was detected in bacterial cell lysates but not in culture supernatants (**Fig. S9**) and it is structurally different from bacterial outer membrane phospholipase A (OMPA) such as *E. coli* PldA because PGN1806 lacks 12-stranded antiparallel β-barrel (**Fig. 1** & **Fig. S2**), a signature structure of OMPA [86–88]. In addition, it is missing other trademark features such as a secretion signal or predicted transmembrane domains. Taken together, these differences suggest that PGN1806 most likely functions as an intracellular enzyme that involves in lipid metabolism and membrane remodeling. Although attempts to determine the crystal structure of PGN1806 were unsuccessful, structural studies of other bacterial PLA₂ enzymes, including ExoU and VipD, have highlighted the challenges associated with their flexible structural regions and requirements for stabilizing partners [5, 54, 55]. Further structural characterization will be important for understanding the catalytic mechanism and substrate specificity of PGN1806.

To investigate the physiological function of PGN1806, we conducted loss-of-function studies. We first found that loss of PGN1806 did not affect bacterial growth in nutrient-rich TSB or serum-containing medium but resulted in a pronounced growth defect in CDM (**Fig. 3**). Interestingly, this defect was rescued by replacing conventional BSA with fatty acid-free crystalline BSA or supplementing the medium with hydrolyzed casein (**Fig. 3**). These findings suggest that the growth defect of the *1806^−^* mutant is associated with the processing and/or utilization of protein-derived nutrients rather than a general deficiency in lipid availability. A similar CDM growth defect has been reported in a gingipain-deficient *P. gingivalis* mutant lacking RgpA and RgpB [69], raising the possibility that altered gingipain activity contributes to the phenotype observed in the *1806^−^* mutant.

Our following up studies revealed that loss of PGN1806 led to a substantial reduction in mature RgpB production, accompanied by increased accumulation of its precursor in the *1806^−^* mutant (**Fig. 5**). Although RgpB remained detectable in culture supernatants, its association with OMVs in the mutant was abolished (**Fig. 5**). Consistent with these observations, the mutant cells exhibited significantly decreased arginine-specific protease activity (**Fig. 5**). These findings suggest that PGN1806 influences RgpB maturation, localization, or functional activity, although its underlying mechanism remains unclear. Because RgpB contributes to extracellular protein degradation and nutrient acquisition [78, 89], its reduced activity may help explain the inability of the *1806^−^* mutant to efficiently utilize conventional BSA in CDM. The rescue by hydrolyzed casein further supports the possibility that the mutant has defects in processing intact protein substrates rather than utilizing peptides and amino acids per se. Similarly, impaired removal of extracellular hemoglobin- and heme-associated components (**Fig. 6**) suggests that PGN1806 also contributes to efficient acquisition of host-derived nutrients such as heme, a key nutrient for *P. gingivalis* growth [80]. These effects may involve reduced RgpB activity as well as other gingipains and hemoglobin-binding proteins [80, 89].

Unexpectedly, deletion of *pgn1806* enhanced bacterial resistance to oxidative and osmotic stress and significantly increased biofilm formation (**Figs. 3 & 4**). These phenotypes suggest that PGN1806 contributes to broader physiological adaptation beyond its role in nutrient metabolism. Previous studies have reported increased biofilm formation in several *P. gingivalis* mutants, including mutants with altered gingipain activity [47, 48, 90–92]. Consistent with these reports, our preliminary protein profiling of biofilm-associated proteins showed that Maf1 and Kgp, two negative regulators of biofilms in *P. gingivalis* [48, 93], were downregulated in the *1806^−^* mutant (**Fig. S10**). In contrast, HtrA (High temperature requirement A) protease and acetyl-CoA hydrolase were upregulated in the mutant. The family of HtrA serine protease acts as molecular chaperones to maintain protein quality under stress conditions [94]. Acetyl-CoA hydrolases catalyze the hydrolysis of acetyl-CoA and produce acetate which in turn promotes bacterial biofilm formation [95, 96]. The collective effects of these proteins might promote stress resistance and biofilm formation in the mutant although the precise mechanism remains to be determined. The increased stress resistance may reflect changes in membrane lipid composition which has been associated with bacterial resistance to environmental stressors [97, 98]. It is also possible that loss of PGN1806 perturbs cell membrane homeostasis which in turn activates bacterial cell envelope stress responses [99]. We will explore these possible mechanisms in future studies.

An additional interesting finding was that deletion of *pgn1806* substantially impaired OMV biogenesis in *P. gingivalis* (**Fig. 6**). OMVs are lipid bilayer-enclosed nanoparticles that primarily contain periplasmic components, along with smaller amounts of cytoplasmic materials. They are typically generated through budding from the bacterial outer membrane, and their biogenesis is influenced by multiple factors, including LPS, phospholipids, and LPS-associated molecules [100, 101]. Similar to other Gram-negative bacteria, *P. gingivalis* produces OMVs containing a diverse array of biologically active components, including LPS, capsular polysaccharides, gingipains, adhesins, and other virulence-associated factors [74, 75, 102]. These vesicles contribute substantially to *P. gingivalis* pathogenesis by facilitating the delivery of virulence factors, modulating host immune responses, and mediating interactions with other members of the oral microbial community [46, 75, 103, 104]. Given the role of PGN1806 in phospholipid hydrolysis and membrane lipid homeostasis, we speculate that PGN1806 contributes to OMV biogenesis by maintaining appropriate phospholipid composition and organization in the outer membrane. Loss of PGN1806 may disrupt membrane lipid homeostasis, thereby altering outer membrane properties and compromising OMV formation and release. Consistent with this possibility, Alaei *et al*. reported that lipid remodeling modulates OMV biogenesis in *P. gingivalis*, supporting a potential link between membrane lipid homeostasis and vesicle production [46].

Our targeted lipidomic analysis revealed substantial alterations in the phospholipid profile of the *1806^−^* mutant, particularly the accumulation of multiple PC and LPC species (**Fig. 8**). The increased PC abundance is consistent with reduced phospholipid hydrolysis following PGN1806 deletion. Interestingly, LPC also accumulated despite being a product of PLA₂-mediated PC hydrolysis. In addition to its PLA₂ activity, ExoU also exhibits lysophospholipase activity [105]. It is therefore possible that PGN1806, like ExoU, possesses dual enzymatic activities, including both PLA₂ and lysophospholipase activities. Such dual activity could explain the simultaneous accumulation of PC and LPC in the *1806^−^* mutant. Thus, the observed lipidomic changes may reflect impaired turnover of both PC and LPC in the absence of PGN1806. Alterations in phospholipid composition may, in turn, influence membrane properties, including rigidity and permeability, potentially contributing to the enhanced stress resistance observed in the mutant. Consistent with this possibility, previous studies have demonstrated that PC can enhance bacterial resistance to various environmental stressors [88, 106, 107]. Furthermore, our preliminary cryo-EM analysis revealed alterations in the cell surface morphology of the *1806^−^* mutant (**Fig. S11A**). However, these morphological changes were not accompanied by detectable differences in membrane hydrophobicity or fluidity (**Fig. S11B, C**). Collectively, these findings establish PGN1806 as an important regulator of phospholipid metabolism and membrane lipid homeostasis in *P. gingivalis*.

Building on the findings of this study, we propose that PGN1806 serves as an important metabolic regulator that links phospholipid homeostasis to nutrient acquisition, gingipain function, bacterial adaptation, and OMV biogenesis (**Fig. 9**). Through its PLA₂ activity and potential lysophospholipase activity, PGN1806 contributes to phospholipid turnover and maintains an appropriate balance of PC, LPC, and other membrane-associated lipids. Loss of PGN1806 disrupts this balance, resulting in altered membrane lipid composition that may affect membrane organization, protein localization, and envelope-associated processes. These changes may indirectly interfere with OMV biogenesis, cargo sorting, as well as RgpB maturation and distribution, which in turn compromise the degradation of extracellular proteins and hemoglobin, thus limiting the availability of peptides, amino acids, and heme required for bacterial growth. Altered phospholipid composition may also modify membrane properties and stress adaptation, potentially explaining the enhanced resistance of the mutant to oxidative and osmotic stress. Furthermore, reduced gingipain activity and altered surface-associated proteins may contribute to enhanced biofilm formation. Thus, we propose that PGN1806 maintains a functional connection between lipid metabolism, gingipain biogenesis, and envelope-associated physiological processes, enabling *P. gingivalis* to coordinate nutrient acquisition, stress adaptation, and biofilm development. This working model provides a framework for understanding the diverse phenotypes associated with PGN1806 deficiency and warrants further investigation.

**Figure 9.**
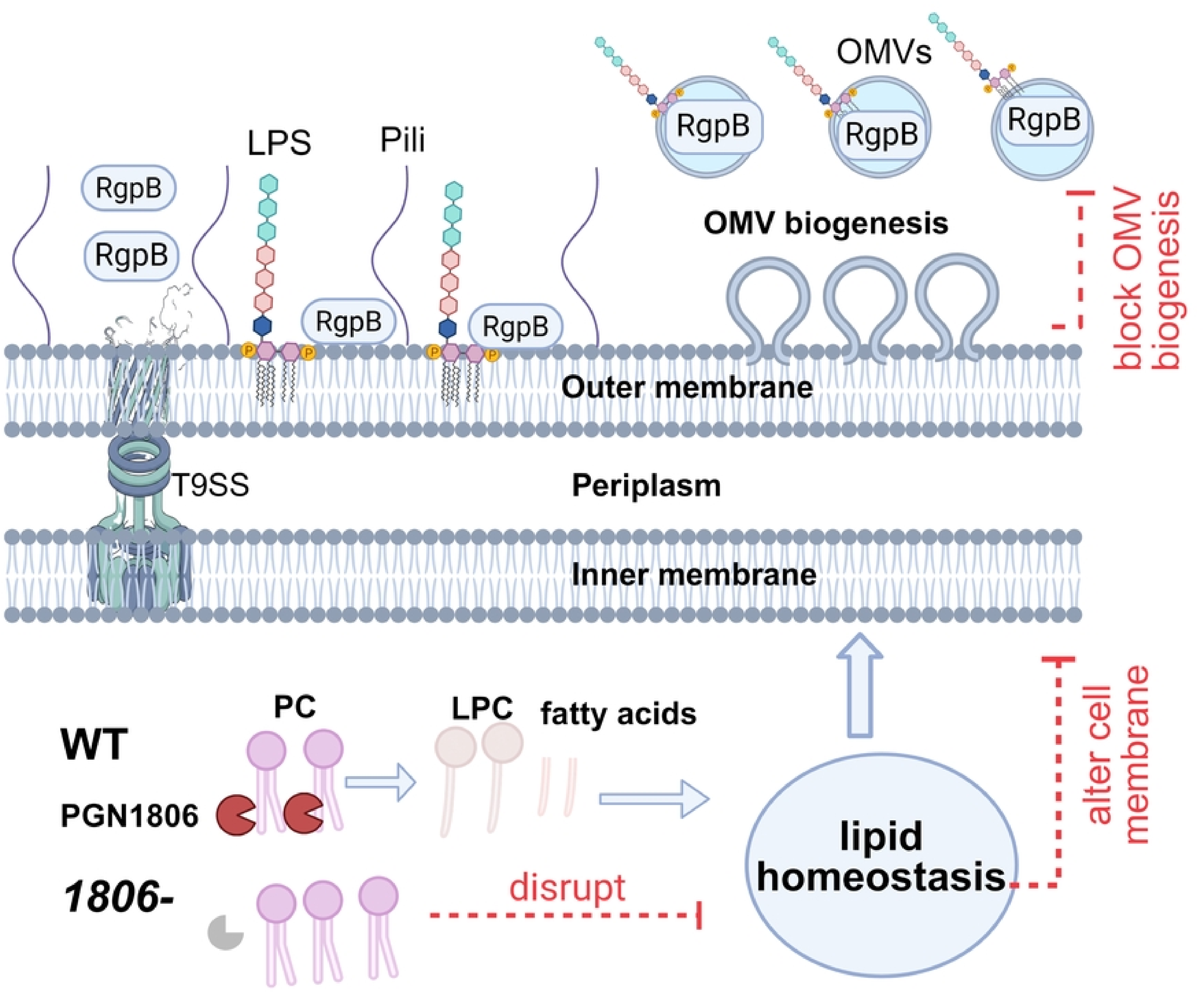
Proposed model illustrating the multifaceted roles of PGN1806 in *P. gingivalis.* PGN1806 contributes to phospholipid turnover through its PLA₂ activity and potential lysophospholipase activity, thereby helping maintain membrane lipid homeostasis, including the balance of PC, LPC, and other lipids. Loss of PGN1806 disrupts this balance, leading to altered membrane lipid composition that may affect membrane organization, protein localization, and envelope-associated processes. These changes may influence OMV biogenesis and cargo sorting, as well as RgpB maturation and distribution, thereby impairing gingipain-associated degradation of extracellular proteins and hemoglobin and limiting the availability of peptides, amino acids, and heme for bacterial growth. Altered membrane lipid composition may also affect membrane properties and stress adaptation, potentially contributing to the enhanced oxidative and osmotic stress resistance observed in the *1806⁻* mutant. In addition, reduced gingipain activity and changes in surface-associated proteins may contribute to increased biofilm formation.

### Limitations and Future studies

We attempted to determine the crystal structure of PGN1806 in the presence or absence of substrates and cofactors. However, despite testing multiple recombinant protein constructs and a range of experimental conditions, we were unable to obtain suitable crystals. A major technical challenge was the tendency of the recombinant proteins to precipitate during crystallization screening, which precluded further structural characterization. Another limitation is that, although PLA₂ enzymes can hydrolyze various phospholipids, including phosphatidylcholine (PC), phosphatidylserine (PS), and phosphatidylethanolamine (PE), our biochemical and targeted lipidomic analyses focused primarily on PC and its metabolites. Further investigation of the substrate specificity of PGN1806 and its potential activity toward other phospholipids will provide a more comprehensive understanding of its enzymatic functions and physiological roles. Finally, we have not yet established the contribution of PGN1806 to *P. gingivalis*-induced inflammation and alveolar bone loss *in vivo*. Addressing this important question will be a key direction for future research. We plan to investigate the role of PGN1806 in periodontal disease pathogenesis using a mouse ligature-induced periodontitis model [108], which will help define its contribution to host inflammatory responses and periodontal tissue destruction.

## MATERIALS AND METHODS

### Bacterial strains and growth conditions

*Porphyromonas gingivalis* wild-type (WT) strain ATCC 33277 [53] and its derived mutants were routinely cultured on trypticase soy agar (TSA) plates supplemented with yeast extract (5.0 µg/mL), hemin (5.0 µg/mL), L-cysteine hydrochloride (0.5 mg/mL), vitamin K (1.0 µg/ml), and 5% defibrinated sheep’s blood (Colorado Serum Company, CO), as previously described [62]. For liquid cultures, bacterial cells were inoculated from TSA plates into trypticase soy broth (TSB) supplemented with the same growth supplements and appropriate antibiotics, including clindamycin (1.0 µg/mL) and/or tetracycline (1.0 µg/mL), as required for strain selection and maintenance. *P. gingivalis* strains were cultured at 37°C under anaerobic conditions in an AS-500 anaerobic chamber (Anaerobic System, CA) maintained with an atmosphere of 90% N₂, 5% H₂, and 5% CO₂, as previously described [62]. *Escherichia coli* NEB5α and BL21(DE3) strains were used for DNA cloning and recombinant protein production, respectively. *E. coli* strains were cultured in Luria-Bertani (LB) medium supplemented with the appropriate antibiotics, including ampicillin (100 µg/mL), kanamycin (50 µg/mL), or chloramphenicol (10 µg/mL).

### Sequence alignment and structural modeling

Multiple sequence alignment was performed using COBALT to compare PGN1806 (BAG34325.1) with three PLA2 homologs: ExoU from *Pseudomonas aeruginosa* (ASM94169.1), VipD from *Legionella pneumophila* (OOK38832.1), and Pat1 from *Rickettsia parkeri* (AFC75101.1). Structural models of dimeric PGN1806 (UniProt accession: B2RLT0) in complex with calcium ions or phosphatidylcholine (PC) were generated using AlphaFold 3. The calcium-bound and PC-bound models yielded pTM/ipTM scores of 0.82/0.76 and 0.72/0.75, respectively.

### Production of PGN1806 recombinant proteins and antibodies

Recombinant PGN1806 proteins were produced in *E. coli* as previously described (59, 60). The full-length PGN1806 gene was codon-optimized for *E. coli* expression and synthesized commercially (GenScript). The synthesized gene was excised from the pUC57 vector and ligated into the pQE80L expression vector using T4 DNA ligase. The same cloning strategy was used to construct the expression plasmids for PGN1043 and the PGN1806 site-directed mutants S43A and D185A. For recombinant protein expression, the resulting pQE80L constructs were introduced into *E. coli* BL21(DE3) harboring the pGROESL plasmid to enhance protein production. Protein expression was induced with 1 mM isopropyl β-D-1-thiogalactopyranoside (IPTG). Protein concentrations were determined using the Pierce BCA Protein Assay Kit according to the manufacturer’s instructions (Thermo Fisher Scientific, Rockford, IL). For large-scale purification, recombinant PGN1806 proteins were purified under native conditions using a HisTrap HP Ni-NTA column (GE Healthcare) connected to an NGC fast protein liquid chromatography (FPLC) system (Bio-Rad). Purified recombinant PGN1806 was used to generate polyclonal antibodies in rats through a fee-for-service with General Bioscience (CA), as previously described [109].

### PLA2 activity assay

The activity of PGN1806 was measured using a commercially available PLA2 fluorometric assay kit (Abcam, ab273278), following the manufacturer’s instructions. For this assay, recombinant PGN1806 proteins were purified separately using HisPur Ni-NTA resin (Thermo Scientific). The assay uses a synthetic thiophospholipid substrate, 1,2-bis(heptanoylthio)-glycerophosphocholine, which is hydrolyzed by PLA2 to generate lysothiophospholipid (LTPL). The resulting product reacts with a fluorogenic probe to produce a fluorescent signal that can be detected at excitation and emission wavelengths of 388 and 513 nm, respectively.

A standard curve was generated according to the manufacturer’s instructions, and enzyme activity was calculated by interpolating fluorescence measurements from the standard curve. One unit (U) of PLA2 activity was defined as the amount of enzyme that generates 1.0 µmol of LTPL per minute at pH 7.5 and 37°C. Unless otherwise indicated, all recombinant proteins, including bee venom PLA2 as a positive control, were tested at a final concentration of 4.0 µM.

To characterize the effects of pH and calcium concentration on enzymatic activity, the assay buffer was prepared according to the manufacturer’s formulation (25 mM Tris-HCl, pH 7.5, 10 mM CaCl₂, 100 mM KCl, and 0.3 mM Triton X-100), with the pH or CaCl₂ concentration adjusted as appropriate for each experiment. Enzyme activities under different conditions were determined by converting fluorescence measurements to enzyme units using the corresponding standard curve. For Michaelis-Menten kinetic analysis, substrate concentrations were varied over a range of 0-1000 μM. Initial reaction velocities were determined at each substrate concentration and plotted against substrate concentration. The resulting data were fitted using nonlinear regression in GraphPad Prism (version 11.1.0) to determine the apparent Michaelis constant (Kₘ) and maximum reaction velocity (Vₘₐₓ).

### Construction of a *pgn1806* deletion mutant and its isogenic complemented strain

An established two-step PCR-based strategy was used to generate an in-frame deletion of the entire *pgn1806* gene. Briefly, the upstream and downstream flanking regions of *pgn1806* were amplified from *P. gingivalis* genomic DNA using primer pairs P1/P2 and P5/P6, respectively. The erythromycin resistance cassette (*ermF*) was amplified using primers P3/P4. The three PCR products were subsequently fused by overlap extension PCR to generate the deletion construct (*pgn1806::ermF*). The resulting fusion product was verified by DNA sequencing (GENEWIZ, NJ), cloned into the pGEM-T Easy vector (Promega), and transformed into *E. coli* NEB5α.

For allelic exchange mutagenesis, the *pgn1806::ermF* vector was linearized, and 10 µg of the linearized DNA was electroporated into WT *P. gingivalis* cells. Following electroporation, the cells were plated onto TSB blood agar plates supplemented with clindamycin (1.0 µg/mL) for selection. Antibiotic-resistant colonies were screened by PCR to confirm the deletion of *pgn1806*. One confirmed deletion mutant, designated *1806⁻*, was selected for further characterization and genetic complementation.

For genetic complementation, the full-length *pgn1806* gene was amplified using primers P7/P8, while its upstream promoter region, located upstream of *pgn1805*, was separately amplified using primers P9/P10. The two PCR products were subsequently fused by overlap extension PCR to generate a DNA fragment containing the *pgn1806* coding sequence and its associated promoter region. The resulting fragment was cloned into the pJET1.2 cloning vector (Thermo Fisher Scientific) and verified by DNA sequencing (GENEWIZ, NJ). The verified insert was excised using BamHI and SphI (New England Biolabs, MA) and subcloned into the *P. gingivalis* shuttle vector pG108K, generating pgn1806/pG108K. Approximately 10 µg of the resulting complementation plasmid was electroporated into the 1806⁻ mutant using a MicroPulser electroporator (Bio-Rad, CA). Following electroporation, the cells were plated onto TSA blood agar plates supplemented with clindamycin (1.0 µg/mL) and tetracycline (1.0 µg/mL) for selection. Antibiotic-resistant colonies were screened for PGN1806 expression by immunoblotting using a polyclonal anti-PGN1806 antibody. One confirmed complemented clone, designated *1806^com^*, was selected for subsequent analyses.

### Gel electrophoresis and immunoblotting analysis

Sodium dodecyl sulfate-polyacrylamide gel electrophoresis (SDS-PAGE) and immunoblotting using enhanced chemiluminescence (ECL) detection were performed as previously described. Briefly, *P. gingivalis* strains were grown overnight in TSB broth, harvested by centrifugation, washed, and resuspended in phosphate-buffered saline (PBS). Approximately, 10-20 μg of total bacterial whole cell lysates were subjected to 12% SDS-PAGE gels, and transferred to polyvinylidene difluoride (PVDF) membranes (Bio-Rad Laboratories). The membrane was then blocked with 5% non-fat skim milk in PBS-T and subsequently incubated with PGN1806 antibody or a commercial anti-RgpB antibody (1:100 dilution; Abbexa, TX, USA) prepared in PBS-T containing 2% non-fat skim milk. Following 3 time washing with PBS-T, the membrane was incubated with horseradish peroxidase (HRP)-conjugated recombinant protein A (1:2,500 dilution) prepared in the same blocking buffer. Immunoreactive bands were detected using an appropriate chemiluminescent substrate and visualized with a ChemiDoc MP Imaging System (Bio-Rad Laboratories).

### RNA isolation, reverse transcription-PCR (RT-PCR), and 5′ rapid amplification of cDNA ends (5′-RACE)

Total RNA was isolated from *P. gingivalis* cells harvested during the late-logarithmic growth phase, as previously described. Briefly, bacterial cells were collected by centrifugation, and total RNA was extracted using the RNeasy Mini Kit (Qiagen) according to the manufacturer’s instructions. Residual genomic DNA was removed using the DNA-free DNase Treatment & Removal Kit (Thermo Fisher Scientific), following the manufacturer’s protocol. RNA was subsequently used for cDNA synthesis with the SuperScript IV VILO Master Mix Kit (Thermo Fisher Scientific), according to the manufacturer’s instructions.

To determine whether *pgn1805-pgn1806-pgn1807-pgn1808* genes are co-transcribed, RT-PCR was performed using three primer pairs targeting the intergenic regions between adjacent genes. PCR amplification was performed using iQ SYBR Green Supermix with a QuantStudio 3 Real-Time PCR System (Applied Biosystems, Waltham, MA). Reactions performed without reverse transcriptase (no-RT controls) were included to assess potential genomic DNA contamination. The transcription start site of the *pgn1805* gene was determined by 5′-RACE using the SMARTer RACE 5′/3′ Kit (Takara Bio, USA), according to the manufacturer’s instructions. The resulting amplification products were cloned into the pJET vector and subjected to DNA sequencing. All primers used for RT-PCR and 5′-RACE are listed in Table S1.

### Measurement of *P. gingivalis* growth under different conditions

To determine whether PGN1806 contributes to bacterial growth under different nutritional and environmental conditions, the growth of *P. gingivalis* WT, 1806⁻, and 1806^com^ strains was evaluated in TSB, chemically defined medium (CDM), and heat-inactivated rabbit serum (HI-RS). These conditions were selected to assess growth under nutrient-rich conditions, defined nutritional conditions, and conditions that mimic the gingival crevicular fluid (GCF) environment, respectively. The CDM base consisted of 10 mM α-ketoglutarate, hemin (5 µg/mL), and vitamin K (1 µg/mL), with the pH adjusted to 7.4, as previously described. As indicated for individual experiments, the CDM was supplemented with 3% (wt/vol) bovine serum albumin (BSA), fatty acid-free BSA, or casein hydrolysate. To mimic the nutritional environment of the gingival crevice, rabbit serum was heat-inactivated at 56°C for 30 min, diluted to 50% (vol/vol) in sterile PBS, and supplemented with hemin and vitamin K, as previously described. To measure bacterial growth, fresh colonies were used to inoculate TSB broth and grown overnight under anaerobic conditions. The following morning, overnight cultures were diluted to an initial OD_600_ of 0.1, inoculated into different growth media. Bacterial growth was monitored by measuring OD_600_ at 0, 3, 6, 24, 48, and 72 h using a Genesys spectrophotometer (Thermo Fisher Scientific, IL).

To evaluate bacterial responses to environmental stress, hydrogen peroxide (H_2_O_2_) or sodium chloride (NaCl) was added to the growth medium at final concentrations of 1 mM and 2.5% (wt/vol), respectively. Bacterial viability was subsequently assessed by determining colony-forming units (CFU). To assess bacterial recovery following NaCl exposure, cultures incubated for 72 h under the high-salt condition were serially diluted in 1× PBS and plated onto TSB agar plates. All cultures were maintained anaerobically at 37°C. Growth curves were repeated in duplicate with three technical replicates. Data are presented as means ± standard errors of the mean (SEM). Statistical significance was determined by two-way analysis of variance (ANOVA), followed by the appropriate multiple-comparisons test for each dataset. A *P* value of <0.05 was considered statistically significant.

### Measuring *P. gingivalis* biofilm formation

Biofilm formation was assessed using sterile, flat-bottom 96-well plates (Corning, NY), as previously described [62, 110, 111]. In brief, overnight *P. gingivalis* cultures were diluted in the appropriate growth medium to an initial OD_600_ of 0.1. Aliquots of 200 µL or 1 mL of the diluted cultures were added to individual wells. The plates were incubated statically for 5 days at 37°C under anaerobic conditions. Following incubation, the culture medium was carefully removed, and the attached biofilms were stained with 0.1% crystal violet for 30 min at room temperature with gentle shaking. The wells were subsequently washed with water to remove unbound crystal violet and air-dried completely. The retained crystal violet was then solubilized by adding 150 µL of 95% ethanol to each well, followed by incubation with gentle shaking at room temperature. Absorbance was measured at 570 nm using a Varioskan LUX multimode microplate reader (Thermo Fisher Scientific). Statistical significance was assessed by one-way analysis of variance (ANOVA), followed by Tukey’s multiple-comparisons test. A *P* value of <0.05 was considered statistically significant.

For microscopic examination, biofilms were grown in 12-well polystyrene plates containing sterile glass coverslips placed at the bottom of each well before inoculation. After 5 days of anaerobic incubation at 37°C, the coverslips were carefully removed, washed with PBS, and fixed with 4% paraformaldehyde. The biofilms were stained with ProLong Diamond antifade mounting medium containing 4′,6-diamidino-2-phenylindole (DAPI; 50 µg/mL) (62). Biofilm-associated bacterial cells were visualized using a KEYENCE BZ-X Series All-in-One fluorescence microscope (Keyence Corporation, Japan) equipped with a 60× objective. To further assess biofilm thickness and multidimensional architecture, samples were examined by confocal laser scanning microscopy using a Zeiss LSM 880 microscope (Carl Zeiss, Germany) equipped with a 100× objective. Images were analyzed using Zeiss software, and fluorescence intensity data were used to generate two-dimensional representations of the biofilm structure (2.5D reconstructions).

### LC-MS/MS analysis

Protein bands were excised from the gel, cut into approximately 1-mm³ cubes, and washed with H₂O for 10 min. Gel pieces were processed using PreOmics reagents with slight modifications. Briefly, samples were incubated with 50 μL LYSE solution at 75°C for 10 min, followed by digestion with 25 μL DIGEST solution at 37°C for 2 h, with continuous mixing at 1,000 rpm. After adding 100 μL STOP solution, samples were transferred to PreOmics spin cartridges and sequentially processed with WASH 1, WASH 2, and ELUTE solutions according to the manufacturer’s protocol. Peptides were eluted twice with 100 μL ELUTE solution and pooled for LC-MS/MS analysis. Peptides were analyzed using an Orbitrap Lumos Tribrid mass spectrometer coupled to an EASY-nLC 1200 system (Thermo Fisher Scientific), equipped with an Aurora XT C18 column (75 μm × 250 mm, 1.7 μm; IonOpticks). Peptides were separated using a 60-min acetonitrile gradient at 300 nL/min and analyzed by data-independent acquisition (DIA), with full MS scans acquired over an *m/z* range of 350-1,200, followed by MS2 scans using a 23.4-Da isolation window and an NCE of 30%. Data were analyzed using Spectronaut (version 21) with the Pulsar search algorithm against *P. gingivalis* and contaminant protein databases. Protein identification used an FDR threshold of less than 1%, and quantification was based on MS2-level peptide intensities.

### Arginine protease activity assay

Overnight *P. gingivalis* cultures were harvested by centrifugation, and the cell pellets were resuspended in 1× PBS. Arginine protease activity was measured using Nα-benzoyl-DL-arginine 4-nitroanilide hydrochloride (BAPNA) as the substrate. The reaction buffer contained 50 mM Tris-HCl (pH 7.4), 5 mM L-cysteine, 5 mM CaCl₂, 5 mM DTT, and 1 mM BAPNA. Reactions were performed in 96-well plates at a final volume of 200 µL. Each reaction was initiated by adding 5.0 × 10⁶ bacterial cells suspended in PBS. The release of p-nitroaniline was monitored by measuring absorbance at 405 nm using a Varioskan LUX multimode microplate reader (Thermo Fisher Scientific) at 37°C for 50 min. Absorbance was recorded over time, and arginine protease activity was determined by calculating the rate of change in absorbance (ΔA405/min) using the maximum linear slope of each reaction.

### OMV preparation and quantification

OMVs were isolated from *P. gingivalis* cultures harvested at early stationary phase, as previously described [74, 104]. Culture volumes were normalized based on OD_600_. Cultures were treated with TLCK (50 µg/mL) and centrifuged at 8,000 × *g* to remove bacterial cells. The resulting supernatants were passed through sterile 0.2-µm filters to remove any remaining bacterial cells. Filtered supernatants were centrifuged at 100,000 × *g* for 1 h using a Type 50.2 Ti fixed-angle rotor in an Optima L-90K ultracentrifuge (Beckman Coulter). The supernatants were discarded, and the OMV pellets were resuspended in 1× PBS and subjected to a second centrifugation at 100,000 × *g* to wash the vesicles. The final OMV pellets were resuspended in 1× PBS for subsequent analysis.

OMV quantification was performed by flow cytometry using a Cytek Aurora flow cytometer equipped with an Extra Small Particle Detector (ESP; Cytek, Bethesda, MD, USA). Samples were analyzed using FlowJo software (version 10.10.1). Apogee size calibration beads (Apogee, catalog numbers 1493 and 1527) were used to estimate OMV particle sizes. The instrument thresholds were set using side scatter (SSC) and red detector 6, and all samples were acquired at low flow speed with an abort rate of less than 10%. Equal injection volumes (26 µL) were used for all samples and controls, including Apogee size calibration beads and buffer-only controls. OMVs were identified based on their size and incorporation of the lipophilic fluorescent dye DIR. Total OMV counts and particle size distributions were determined, with particles categorized into size bins of > 80, 80 -120, 120 - 180, 180 -240, 240 -500, and > 500 nm. Forward scatter (FSC) and side scatter (SSC) profiles for one of the 5 technical replicates are provided in the Supplementary Materials.

### Cryo-EM sample preparation and imaging

Cryo-EM specimens were prepared on holey carbon grids (Quantifoil R2/1, 200-mesh copper). Grids were glow-discharged for approximately 30 s before applying 5 µL of OMV samples. Excess liquid was removed by blotting with filter paper (Whatman) for 6 s, followed by plunge-freezing in a liquid ethane–propane mixture using a GP2 plunge freezer (Leica). The environmental chamber was maintained at 25 °C and 90% relative humidity throughout vitrification. Cryo-EM specimens were imaged using a 200-kV Glacios transmission electron microscope (Thermo Fisher Scientific) equipped with a K3 direct electron detector (Gatan). Images were acquired using SerialEM [112] at a nominal magnification of 17,500× and a defocus of –2.0 µm. Each movie was recorded over 4 s with 40 frames and a total electron dose of ∼20 e⁻/Å^2^. Images were saved with 2× binning, yielding a pixel size of 4.69 Å/pixel. A total of 15, 24, and 13 cryo-EM micrographs were collected from OMVs derived from WT, *1806⁻*, and *1806^com^* strains, respectively.

### 2D classification analysis of OMVs

QuantiFoil Cu R2/2, 300-mesh holey grids were glow-discharged for 10 s at 25 mA and loaded with 4 μL of purified *P. gingivalis* OMVs. Grids were blotted for 3 s at 4°C and 95% humidity and plunge-frozen in liquid ethane using a Vitrobot Mark IV (Thermo Fisher Scientific). Grids were stored in liquid nitrogen until imaging. Cryo-EM data were collected using a Thermo Fisher Tundra microscope operated at 100 kV with a Ceta-F CMOS camera at a nominal magnification of 110,000× (1.22 Å/pixel) and a total electron dose of 40 e⁻/Å^2^. A total of 124 micrographs were collected at defocus values ranging from −1.5 to −0.5 μm. Image processing was performed using CryoSPARC v4.6.0 [113], including beam-induced motion correction and CTF estimation in CryoSPARC Live. Particles were initially picked manually and subsequently subjected to template-based picking, yielding 43,544 particles. Following particle extraction and two rounds of 2D classification, 1,945 particles representing OMVs with discernible double-membrane structures were selected for further analysis.

### Hemagglutination assay

Ability of *P. gingivalis* to aggregate red blood cells (RBCs) was tested as previously described [114]. In brief, overnight cultures of *P. gingivalis* were subjected to centrifugation at 3,000 rpm. The resulting cell pellets were washed with 1XPBS and resuspended in PBS to an OD_600_ of 3.0. The cell suspensions were then serially twofold diluted for the assay. 50 µl of each serial dilution was mixed with an equal volume of sheep blood erythrocyte suspension [1% (v/v) in PBS], placed in a U-bottom microtiter plate, and incubated at RT for 3h.

### Heme and hemoglobin depletion assay

The ability of the *P. gingivalis* to acquire heme and hemoglobin was evaluated using a spectrophotometric time-course assay, as previously documented [80, 89]. Briefly, bacterial cultures were incubated in the presence of 5% sheep blood suspended in sterile 1× PBS. A bacteria-free preparation containing the same concentration of sheep blood in PBS was included as a negative control to account for background absorbance and spontaneous changes in blood components during incubation. Samples were collected at 24, 48, and 72 h, and full absorbance spectra were recorded using a Varioskan LUX multimode microplate reader (Thermo Fisher Scientific). In addition, triplicate 200-µL aliquots from each sample were transferred to flat-bottom 96-well microtiter plates, and absorbance was measured at 414 and 540 nm as indicators of changes in heme- and hemoglobin-associated absorbance, respectively. All measurements were performed using identical plate formats and reader settings to ensure consistency across samples. Relative heme and hemoglobin depletion was calculated using the following equation: % heme/hemoglobin depletion = 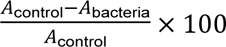, where *A*_control_ and *A*_bacteria_ represent absorbance values of bacteria-free controls and bacteria-containing samples, respectively.

### Membrane hydrophobicity assay

The membrane hydrophobicity of *P. gingivalis* cells was measured using n-hexadecane as described before [63]. In brief, overnight *P. gingivalis* cultures were harvested by centrifugation, washed with 1XPBS, and then resuspended in PUM buffer (150 mM potassium phosphate, 30 mM urea, and 0.8 mM magnesium sulfate at pH 7.1). Cell numbers were normalized at OD_600_ and 3.0 mL of cell suspensions were placed into a clear test tube and then mixed with 400µL of *n-*hexadecane (Sigma-Aldrich, MO). The tubes were vortexed for 60 seconds and then set aside for 15 minutes at RT to allow the aqueous and hydrophobic layers to separate. Samples of cell suspensions were taken before and after the addition of n-hexadecane to calculate % adherence as follows: [(OD_Before_ – OD_After_) / OD_Before_] × 100. Optical density was measured at OD_550_ using a Varioskan LUX multimode plate reader (Thermo Fisher). PUM buffer with hexadecane was used as a blank control. These assays were performed in triplicate; the final readouts were expressed as means ± standard errors of means (SEM). Statistical analysis was performed using one-way ANOVA followed by Tukey’s multiple comparisons at *P* < 0.05.

### Membrane fluidity assay

The membrane fluidity of *P. gingivalis* cells was measured by spectroscopic analysis with a fluorescent membrane dye Laurdan, as described before [115]. Laurdan (6-dodecanoyl-N,N-dimethyl-2-naphthylamine) incorporates into the cell membrane and emits an emission wavelength shift depending on the amount of water molecules in the membrane. *P. gingivalis* cells were normalized to an OD_600_ of 2.0 with 1XPBS at 37°C. Laurdan reagent (Invitrogen Catalog No. D250) was added at a concentration of 10 µM. The samples were vortexed and incubated for 10 min at 37°C. The resulting cells were harvested by centrifugation and washed 4 times with pre-warmed (37°C) Laurdan buffer containing 137 mM NaCl, 2.7 mM KCl, 10 mM Na2HPO4, 1.8 mM KH2PO4, 0.2% glucose, and 1% N,N-dimethylformamide. The fluorescence measurement was performed (excitation: 350 nm, emission: 460 and 500 nm).

### Targeted lipidomic analysis

*P. gingivalis* cells were grown in overnight cultures and inoculated into 100 mL TSB medium. Cultures were incubated until stationary phase (OD_600_ ≈ 1.4), and bacterial cell concentrations were normalized based on OD_600_ measurements. Cells were harvested by centrifugation at 8,000 × *g* for 20 min, and the resulting pellets were weighed for subsequent normalization. Cell pellets were transferred into 13 × 100-mm borosilicate glass tubes with Teflon-lined caps (catalog no. 60827-453; VWR, West Chester, PA, USA). Lipids were extracted by adding 1 mL of methanol, followed by an additional 1 mL of methanol and 1 mL of chloroform. An internal standard mixture (10 µL) containing 17:0/17:0 phosphatidylcholine (PC) and 17:0 lysophosphatidylcholine (LPC) (Avanti Polar Lipids, Alabaster, AL, USA) was added to each sample. Samples were homogenized by sonication for 30 s at room temperature and incubated overnight at 4°C. Cellular debris was removed by centrifugation at 5,000 × *g* for 5 min, and the supernatants were transferred to clean tubes and evaporated to dryness using a SpeedVac. Dried extracts were reconstituted in 200 µL of the initial mobile-phase solvent, sonicated for approximately 15 s, and centrifuged for 5 min. The clarified supernatants were transferred to autosampler vials for LC-MS/MS analysis.

Lipid analysis was performed using a Shimadzu Nexera LC-30AD UPLC system equipped with a SIL-30AC autosampler and DGU-20A5R degasser, coupled to an AB Sciex 5500 QTRAP mass spectrometer (SCIEX, Framingham, MA, USA) operated in triple-quadrupole mode. Precursor-to-product ion transitions were monitored using nitrogen (N₂) as the collision gas, with collision energies ranging from 30 to 120 eV, and the ion source temperature maintained at 500°C. Reverse-phase UPLC separation was performed at a flow rate of 0.7 mL/min, an injection volume of 5 µL, and a column temperature of 60°C. Mobile phase A consisted of acetonitrile/water (60:40) containing 0.1% formic acid and 10 mM ammonium formate, while mobile phase B consisted of acetonitrile/isopropanol (10:90) containing the same additives. Lipids were separated using the following 10.1-min gradient: 10% B (0–1 min), 10-60% B (1 - 4 min), 60% B (4 -5 min), 60 -100% B (5 - 7 min), 100% B (7 - 8 min), 100 - 10% B (8 - 8.1 min), and 10% B (8.1 -10.1 min).

## ACKNOWLEDGEMENTS

This work was supported by NIH grants DE023080, DE034063, and DE035482 to C. Li, R35GM122535 to B. Crane and F31DE035006 to K. Hustus. Cryo-EM data were collected at the Yale Cryo-EM Resource, which is supported in part by NIH grant S10OD023603. The Virginia Commonwealth University Cryo-EM facility was supported in part with funding from the Virginia General Assembly Higher Education Equipment Trust Fund (HEETF). VCU Massey Cancer Center Lipidomics and Metabolomics Shared Resource is supported in part with funding from NIH-NCI Cancer Center Support Grant P30 CA016059. We thank Dr. Lin Zhao for assistance with ultracentrifugation, Dr. Janina Lewis for providing the pG108 shuttle vector, Dr. Ross Belvin for helpful discussions, Dr. Christopher Pham for sharing *P. gingivalis porT* mutant, and Madison Isbell for assistance with flow cytometry.

